# Trial by Trial Cue Congruency Modulates Processing Dynamics and Decision Choices in Economic Inequality

**DOI:** 10.64898/2026.12.17.774939

**Authors:** Vinay Krishna, Azizuddin Khan

**Author notes:** All correspondences to be made to the second author.

## Abstract

Inequity aversion is characterised by a preference for equal distribution of money between two individuals. However, it is unclear if inequity aversion is an absolute response to numerical inequality or a relative choice influenced by social expectations. Though expectations affect the inequity aversion, empirical findings argue that these decisions are merely reactive which implies an absolute decision threshold. Therefore, the current study investigates whether inequity aversion is absolute or relative to the expectations. A one-shot Ultimatum Game (UG) identified participants with inequity aversion (*n*=30, Mean age= 25.5 years, *SD* =3.14) based on the rejection rate of unequal offers. Following this, participants played a series of UGs in which prior information regarding the proposer’s average offer served as a trial wise cue. The cue was categorised at ₹100, ₹200, ₹300 and ₹400 levels. Subsequently, cue congruency was manipulated within the group by presenting offers that either matched or violated the expectations. A repeated measures ANOVA showed a significant interaction between prior information and congruency. Although equal offers were rarely rejected, rejection rates for unequal offers were significantly higher in incongruent than congruent trials. Overall, current study is an evidence for expectation-modulated (in)equality processing rather than a disproof of absolute inequity aversion.

## Introduction

When distributing money with a stranger do people have an absolute preference for equality or, is the preference affected by context of distribution. The principle of inequity aversion states that individuals strongly dislike receiving unequal offers from strangers in an absolute manner (Tomasello, 2019). Alternatively, various forms of social contexts such as merit, morality, or kindness of the interacting partner influences the inequity aversion (Siemoneit, 2023; Vavra et al., 2024). Hence, it is unclear if individuals are sensitive to inequality in an absolute manner or affected by the prior information of the partner.

For instance, the effect of prior information about partners’ identity on the rejection of unfair offers was investigated (R. Wang et al., 2020). The study found no interaction effect of fairness and group identity on the rejection rate. Further, having prior information about the shared identity of participant and the partner did not influence the response to offers in resource distribution (Moser et al., 2014). These findings indicate that participants overlooked prior information of partner features when responding to offers made by them. Moreover, it is argued that response to (un)fairness in resource distribution is influenced by participants’ social value orientation rather than partners’ description (Karagonlar & Kuhlman, 2013). Consequently, these findings imply that rejection of (in)equality is driven by absolute inequity aversion motives.

However, it has been argued that inequality aversion is not absolute and driven by contextual features like prior information of interacting partners (Chen et al., 2023; Fan et al., 2024; Vavra et al., 2018). For example, describing interacting partner to be generous as opposed to selfish notably increased the acceptance of unequal offers given by him/her (Fan et al., 2024). Similarly, morally transgressive description of partner as compared to neutral description, significantly reduced the acceptance of unequal offers made by them (Chen et al., 2023). Additionally, knowing average and variance of the previous offers made by the partner significantly influenced acceptance of inequality (Vavra et al., 2018). These findings suggest that both qualitative and quantitative descriptions of the partner influenced the acceptance of inequality.

The observed inconsistency impairs the understanding of human behaviour in resource distribution context. Henceforth, it is necessary to understand the mechanisms through which prior information operates in a decision-making context. It is suggested that prior information builds the expectations about upcoming events in a decision-making scenario (Heilman et al., 2025). Also, faster and accurate responses are observed when the expectation evoked by prior information matches the upcoming event (De Zwart et al., 2025; Posner, 2024; Posner et al., 1980). Similarly, people take longer to respond when the expectation of equality is violated (Y.-J. Wang & Liu, 2025) which implies a temporal cost to process events incongruent with expectations. The delay in responding to incongruent events is a behavioural signature of cognitive conflict, where the brain must resolve the interference between an internal expectation of equality and external reality (Fusco et al., 2026; Schmidt et al., 2020). Similar influence of expectation violations on equality preference challenges the absolute nature of inequity aversion.

Moreover, individuals’ response to (un)fairness in resource distribution was notably influenced by a blockwise violation of fairness expectations (Giorgetta et al., 2021). In the study participants responded to monetary offers from two different groups of proposers, one that mostly offered fair offers (high expectation) and the other which mostly offered unfair offers (low expectation). It was found that interacting with a mostly fair group built an internal expectation of fairness which served as a reference point for upcoming offers. Similarly, manipulating the (in)consistent nature of interacting players in a blockwise manner violated participants’ internal expectations about upcoming events and significantly affected the fairness preference (Gerten et al., 2022).

While blockwise manipulation of expectations influences fairness decisions (Gerten et al., 2022; Giorgetta et al., 2021), such designs are often confounded by late correction mechanisms (Bugg, 2014; Bugg & Smallwood, 2016). In blockwise manipulations, participants may respond reactively to the decision event rather than relying on prior expectations (Bugg, 2014). Thereby, it is suggested that blockwise manipulation is insufficient to imply that goal or preference maintenance is expectation-driven (Bugg & Smallwood, 2016). Alternatively, providing cues on a trial-by-trial basis evokes explicit expectations which enables a direct measurement of cue-congruency effects (Suh & Bugg, 2021). While trial wise manipulation of cues congruency has been extensively studied in decisions underlying motor movements, language activations and impulse regulation (Hou & Meng, 2022; Liebrand et al., 2017; Portugal et al., 2018; Spinelli et al., 2022), its role in economic decisions remain under researched. Similarly, if inequity aversion is absolute then there should be no influence of (in)congruent priors on the response to offers in resource distribution.

Therefore, the current study attempts to investigate whether inequity is an absolute phenomenon or relative to the expectation of the agent. A one-shot Ultimatum Game (UG) was used and based on the rejection rate of unequal offers, participants with inequity aversion were identified. Following a one-shot UG, screened in participants played a series of UG with prior information about the interacting partner. Subsequently, a within group design was used to manipulate the categories and congruency of prior information. By using a trialwise cueing paradigm, we avoid the confounding effects of reactive responding and identify the a priori integration of social expectations in inequity aversion. In this manner, the current study addresses the relative vs absolute nature of inequity aversion using the framework of cue congruency. If the inequity aversion is absolute, then manipulation of prior information (cue) and its congruency should not affect the participants’ response. However, any notable influence of prior information implies the relative nature of the preference in resource distribution. Thus, based on cue congruency framework, current study provides novel insights to the debate about relative vs absolute nature of inequity aversion.

## Method

### Method for UG Screening

#### Participants

A total of 105 participants were initially recruited for the UG screening of whom 68 (64.8%) were male (Mean age= 25.2 years, SD =3.11), and 37 (35.2%) were female participants (Mean age= 25.5 years, SD =3.14). Participants were recruited from the Maharashtra region in India, had an undergraduate degree as a minimum educational qualification level, and had normal or corrected-to-normal vision. The study is approved under Institute Ethics Committee belonging to Indian Institute of Technology Bombay. IEC No.:IITB-IEC/2022/020. All procedures performed in this study involving human participants were in accordance with the ethical standards of the Institute Ethics Committee (Reference number: IITB-IEC/2022/020) and with the 1964 Helsinki Declaration and its later amendments. Informed consent was obtained from all individual participants included in the study.

### Material

#### UG

UG is extensively used to understand how individuals respond to offers in RD (Güth et al., 1982). In this game, an amount of money must be split between two individuals, where one individual is the proposer and the other is the respondent. The proposer offers a share of the money to the responder, which the responder may accept or reject. If the responder accepts the share, then both individuals receive the money according to the proposed split. However, if the responder rejects it, then neither individual receives anything. The purpose of the screening was to identify participants with the highest and the lowest rejection rate for unequal offers (ref Fig 1). Participants with the highest rejection rate were called rejectors, and the lowest rejection rate were called acceptors.

**Fig 1.**
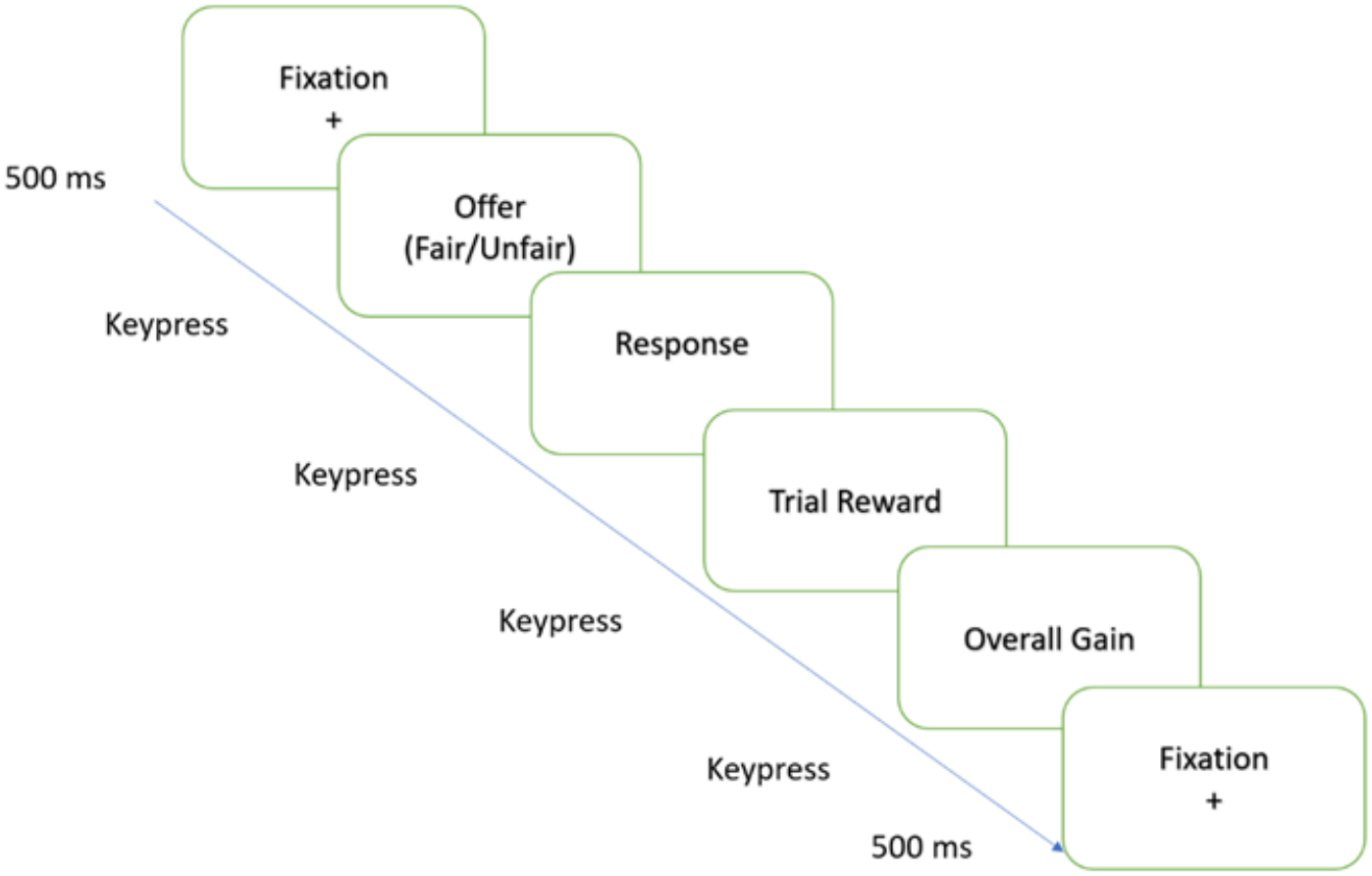
Figure Showing the Trial Sequence of an Ultimatum Game (UG) Screening. *Note:* The figure shows the appearance of events in a single trial sequence of a Ultimatum Game (UG) screening

#### Procedure

The experiment was conducted in a quiet, standard-lit room, and the participants were recorded individually. The experiment stimuli were presented on the HP Pavilion Laptop 14 series. The monitor was a 14-inch diagonal FHD display of uniform luminance for all the participants. The display screen had a resolution of 1024 pixels x 768 pixels and a refresh rate of 60 Hz. Open Sesame latest stable version 3.3.14 Lentiform Loewenfeld was used to present experimental stimuli. Participants were monetarily compensated for their participation in the study. Prior to the study, ethical clearance was obtained from the Institute Ethics Committee. The participants were seated at a distance of 60 cm from the monitor, and their responses were recorded. The compensation was independent of their performance in the experimental tasks.

In the screening procedure, incentivised ‘one-shot Ultimatum Games’ were played with sixteen different uniquely named sham proposers. Participants were told a story in which they had to imagine playing with the sham proposers in a real-world setting. They were told that a few random strangers (proposers) would approach participants with a proposition. These proposers were offered ₹1000 under the condition that they had to share it with the participant. Each participant was clearly instructed that he/she would be responding to the proposers’ pre-generated offers. They were instructed that they would be playing a single round of the game with each proposer. The instructions were presented to the participants on the screen (ref to Fig 2). They were requested to ask for queries regarding the instructions. Participants had to acknowledge that they understood the instructions with a button press. Participants were told in the instruction phase that the offers presented on-screen were generated by real people (’proposers’) who had previously participated in the study. Each trial displayed a unique named proposer profile to maintain individual interaction context. However, participants were later fully debriefed regarding the pre-programmed nature of the offer, proposer profile and manipulation of expectation cues. Finally, participants were monetarily compensated for their time.

**Fig 2.**
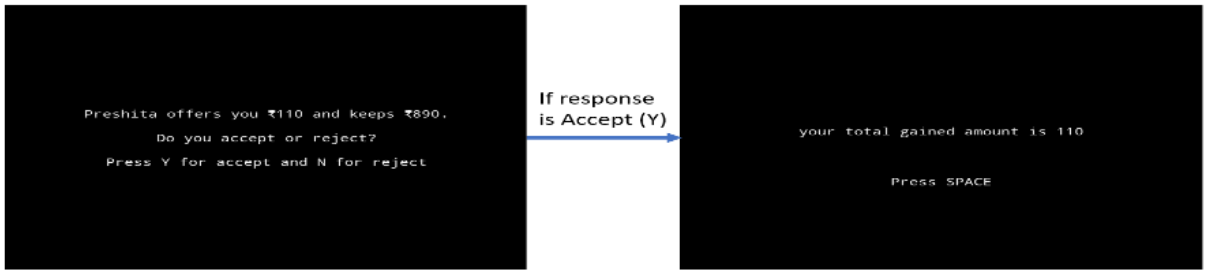
Figure showing the presentation of offer to a participant in one of the trials. *Note:* The figure shows a trial sequence where acceptance leads to a subsequent amount gained.

All the participants played the role of responders throughout the study. Each round involved splitting a sum of ₹1000, and the offers were presented in a randomised order. Half of the presented offers were control trials in which the proposer offered to split the money equally (₹500 each). The other half were the critical trials in which the participants were presented with an unequal amount. In these critical trials, the larger part was allotted to sham proposers and the smaller part to participants (two trials of unequal offers in each condition of ₹900: ₹100; ₹800: ₹200; ₹700: ₹300; ₹600: ₹400 and 8 offers of equal condition ₹500 : ₹500). Thus, a total of sixteen trials of UG were played by each participant. To ensure each trial was independent, participants were informed that their decision for the current offer would not be communicated to the subsequent proposers.

### Summary of UG screening

The mean rejection rate decreased as the offer size increased. While equal offers were never rejected, an offer of ₹100 was rejected the most (ref Table 1).

**Table 1.** Descriptives of rejection rate of different offers in UG screening.

| ₹100 | ₹200 | ₹300 | ₹400 | ₹500 |
|---|---|---|---|---|
| Mean = 59.1<br>SD = 45.6 | Mean = 50.0<br>SD = 47.3 | Mean = 32.7<br>SD = 43.3 | Mean = 15.4<br>SD = 33.5 | Mean = 0 |

*Note:* The table shows that mean rejection of offers decreases as the amount increases

A repeated measures ANOVA was performed to test the significance of offer type on the rate of acceptance. The test revealed a significant effect of offer type on the acceptance rate: *F*(4,412) = 61.8, *p* < .001, Partial *η2* = 0.375. Acceptance rates increased monotonically with offer size. ₹100 was accepted significantly less than all higher offers; ₹200 exceeded ₹100 but was lower than ₹300–₹500; ₹300 exceeded ₹100–₹200 but was lower than ₹400–₹500; ₹400 exceeded ₹100–₹300 but was lower than ₹500; and ₹500 exceeded all lower offers (all *p* < .05/.001).

Based on the most and the least rejection rates, participants were differentiated into two groups: rejectors and acceptors. Overall, 30 rejectors including 16 males (Mean age= 24.6 years SD = 2.5); 14 female (Mean age = 26.2 years SD = 2.4)

### Material and Measure

#### Ultimatum Game with Prior Information

The game in the current experiment was similar to the UG in the screening round. In the current experiment, before each offer, a prior information about the proposer was given to the participants. The rejection behaviour of participants was observed for the following categories of prior information: ₹100, ₹200, ₹300, ₹400.

Further, participants received offers in the prior information conditions that were either congruent or incongruent to the prior information categories. Thus, prior information conditions were operationalised at three levels: “lower than the average offer”, “similar to average offer”, and “equal condition”. In conditions “lower than the average” (incongruent), researchers presented participants with offers lesser than the average offer value mentioned in the prior information category. In “similar to average” (congruent) conditions, the offered amount was similar to the value mentioned in the prior information category. In the equal condition (incongruent) responders received an equal split that is ₹500. Thus, offers were presented to participants in a 2:1 ratio of congruent to incongruent trials (ref. Table 2). By having more frequent congruent trials, the design ensured the credibility of the prior information. Thus, allowing participants to form reliable expectations.

**Table 2.** Table showing different prior information categories and conditions in which offers were presented.

| Prior Information Category | Less than Average (Incongruent) | Similar to average (Congruent) | Equal Condition (Incongruent) |
|---|---|---|---|
| ₹100 | <₹100 | ~₹100 | ₹500 |
| ₹200 | <₹200 | ~₹200 | ₹500 |
| ₹300 | <₹300 | ~₹300 | ₹500 |
| ₹400 | <₹400 | ~₹400 | ₹500 |

*Note*: The table shows that incongruent: congruent ratio of presented offers was 2:1

Participants with the mentioned treatment, played 56 trials of the Ultimatum Game and the rejection behaviour was measured. Participants were informed about the money accumulated after each trial in the experiment. At the end of the experiment, researchers paid one per cent of the money accumulated to the participants in real. In this manner an incentivised UG across different categories and conditions of prior information was administered on the participants (ref Fig 3).

**Fig 3.**
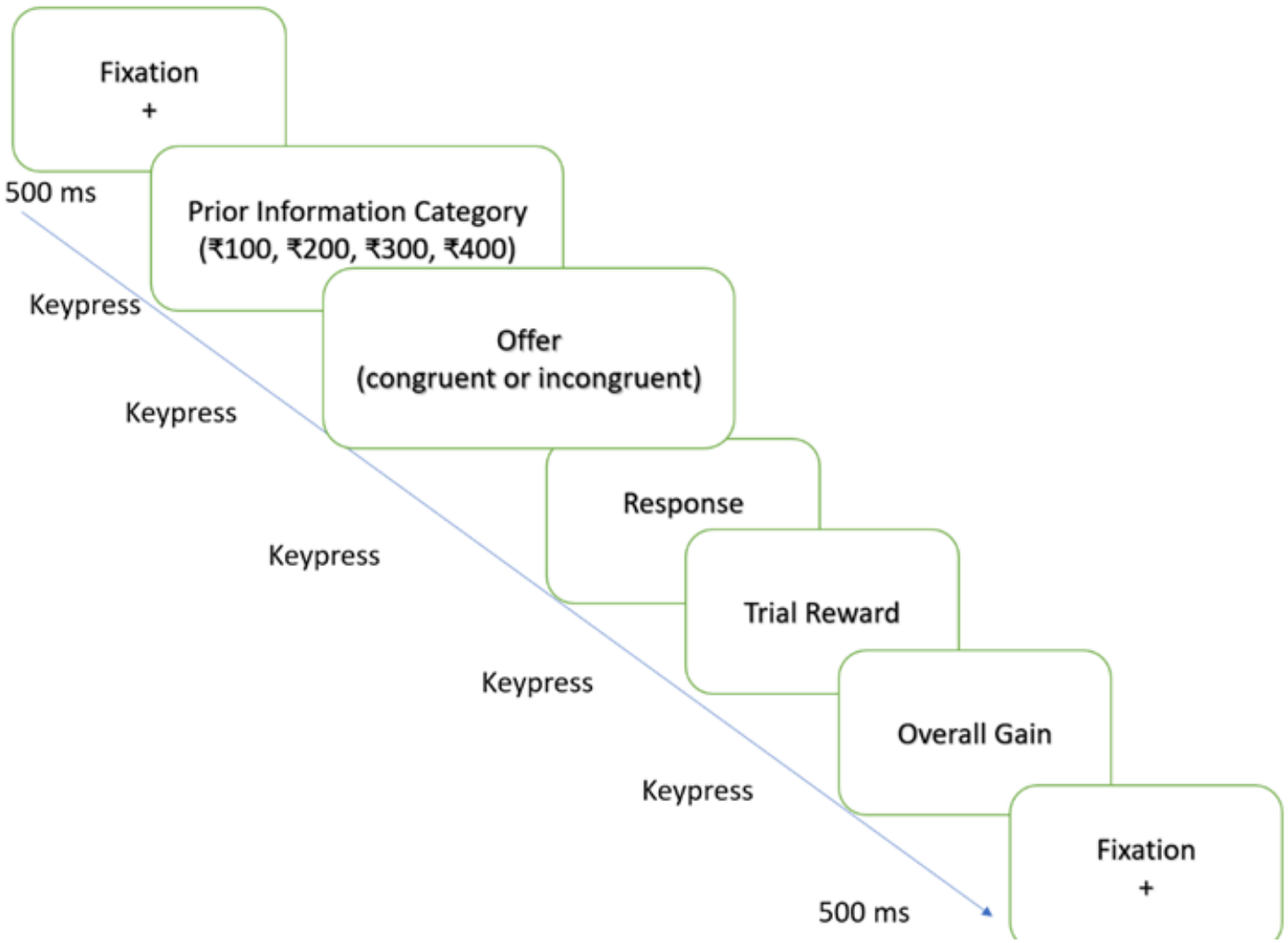
Figure Showing the Trial Sequence of an Incentivised Ultimatum Game (UG) Across Different Prior Information Categories and Conditions. *Note:* The figure shows the appearance of events in a single trial sequence of an Ultimatum Game (UG) across different prior information categories and conditions

#### Procedure

The procedure of the study was similar to UG Screening with the addition that in the current UG 0.5% of the total money earned in the game would be paid to them for real.

#### Design

The study used 4 prior information categories (₹100, ₹200, ₹300, ₹400) X 3 prior information conditions (less than the average, similar to average and equal) within factorial design.

## Results

The analysis was conducted to test the effect of prior information on rejection of unequal offers in UG. As a robustness check, authors conducted a repeated measures ANOVA to investigate the early and late trial effects and its associated interaction with congruency. Participants were faster in later trials for taking decision (accept or reject) as compared to earlier trials (*F*(1,29) = 43.911, *p*<0.001, Partial *η^2^* = 0.602). However, there was no interaction effect between block (first half which are coded as early and second half which are coded as late trials) with cue congruency (*F*(1,29) = 0.122, *p*=0.729, Partial *η^2^* = 0.004). Also, the effects of early and later trials were not observed on rejection rate (*F*(1,29) =0.1339, *p*=0.717, Partial *η^2^* = 0.005). Likewise, there was no block X congruency effect observed on the rejection rate (*F*(1,29) = 0.022, *p*=0.882, Partial *η^2^* = 0.001).

The descriptive results show that the mean rejection rate is higher for the “less than average” as compared to “similar to average” and “equal” conditions. Consistently, the mean rejection rate of “equal” condition is the least across different conditions of prior information (ref Table 3). Crucially, the mean RT is higher for the “less than average” as compared to “similar to average” prior information condition. Also, the mean RT of “equal” is the least for all prior information categories (ref Table 4).

**Table 3.** Table showing prior cue, expected amount, actual offer, congruency, violation direction, mean and standard deviation of rate.

| Prior Cue (average offer in ₹) | Expected amount (in ₹) | Actual Offer (in ₹) | Congruency | Violation Direction | Objective Fairness | Mean RT (in ms) | Standard Deviation |
|---|---|---|---|---|---|---|---|
| 100 | 100 | Less than average offer | Incongruent | Negative | Unfair | 0.84 | 0.27 |
|  | 100 | Equal offer | Incongruent | Positive | Fair | 0.02 | 0.13 |
|  | 100 | Similar to average offer | Congruent | Nil | Unfair | 0.69 | 0.38 |
| 200 | 200 | Less than average offer | Incongruent | Negative | Unfair | 0.86 | 0.26 |
|  | 200 | Equal offer | Incongruent | Positive | Fair | 0.01 | 0.09 |
|  | 200 | Similar to average offer | Congruent | Nil | Unfair | 0.65 | 0.39 |
| 300 | 300 | Less than average offer | Incongruent | Negative | Unfair | 0.80 | 0.31 |
|  | 300 | Equal offer | Incongruent | Positive | Fair | 0.01 | 0.06 |
|  | 300 | Similar to average offer | Congruent | Nil | Unfair | 0.48 | 0.45 |
| 400 | 400 | Less than average offer | Incongruent | Negative | Unfair | 0.61 | 0.43 |
|  | 400 | Equal offer | Incongruent | Positive | Fair | 0.008 | 0.04 |
|  | 400 | Similar to average offer | Congruent | Nil | Unfair | 0.15 | 0.34 |

*Note:* The descriptive results show that rejection rates are highest for "less than average" conditions and lowest for the "equal" condition.

**Table 4.** Table showing prior cue, expected amount, actual offer, congruency, violation direction, mean and standard deviation of rejection times.

|  |  |  |  |  |  |  |  |
|---|---|---|---|---|---|---|---|
| 100 | 100 | Less than average offer | Incongruent | Negative | Unfair | 1620.85 | 748.59 |
|  | 100 | Equal offer | Incongruent | Positive | Fair | 59.57 | 326.32 |
|  | 100 | Similar to average offer | Congruent | Nil | Unfair | 1353.03 | 853.84 |
| 200 | 200 | Less than average offer | Incongruent | Negative | Unfair | 1498.00 | 637.89 |
|  | 200 | Equal offer | Incongruent | Positive | Fair | 30.45 | 166.81 |
|  | 200 | Similar to average offer | Congruent | Nil | Unfair | 1463.98 | 1109.63 |
| 300 | 300 | Less than average offer | Incongruent | Negative | Unfair | 1631.61 | 808.02 |
|  | 300 | Equal offer | Incongruent | Positive | Fair | 29.41 | 113.18 |
|  | 300 | Similar to average offer | Congruent | Nil | Unfair | 1020.79 | 1020.27 |
| 400 | 400 | Less than average offer | Incongruent | Negative | Unfair | 1271.88 | 917.97 |
|  | 400 | Equal offer | Incongruent | Positive | Fair | 19.54 | 107.03 |
|  | 400 | Similar to average offer | Congruent | Nil | Unfair | 333.86 | 712.70 |

*Note:* The descriptive results show that mean RT is highest for "less than average" condition and lowest for the "equal" condition.

### Rejection Rates

To analyse the effect of expectations on inequity aversion, a repeated measures ANOVA on rejection rates was performed. A significant main effect of prior information category (*F* (3, 87) *= 22, p <*0 .001, Partial *η^2^ =* 0.431), shows that rejection rates decreased as the offer amount increased. Further, the congruency of prior information condition showed a main effect of expectation on responses (*F* (2, 58) = 113.9, *p* < 0.001, Partial *η^2^* = 0.797). Also, a significant interaction between category and condition was observed (*F* (6, 174) = 11.2, *p* < 0.001, Partial *η^2^* = 0.278). Post-hoc paired t-tests revealed that participants were significantly more likely to reject when they received offers in “less than average” (incongruent) compared to “similar to average” (congruent) across multiple levels (Table 5). In specific, individuals rejected offers in ₹200 – less than average (Mean = 0.86, SD = 0.26) condition as compared to ₹100 – similar to average (Mean = 0.69, SD = 0.38) *t* (29) = -3.427*, p =* 0.002. Also, ₹300 – less than average (Mean = .80, SD = 0.31) were rejected notably more than ₹200 – similar to average (Mean = 0.65, SD = 0.39), *t* (29) *= -*2.288*, p =* 0.030. Similarly, ₹400 – less than average (Mean = 0.61, SD = 0.43) was notably more than ₹300 – similar to average (Mean = 0.48, SD = 0.45), t (29) = -2.075, p = 0.047. These findings indicate that a negative violation of expectation (receiving less than promised) significantly increased the likelihood of rejection (ref Fig 4). Moreover, a Generalized Linear Mixed-Effects Model (GLMM) predicting decision choices (0 =Accept, 1 = Reject) for trials excluding the equal offers was performed. The model considered Offer Category, Cue Condition, and their interaction as fixed effects whereas participant ID was included as random slopes. The estimated probability of rejection rate (Table 6) and pairwise comparisons of rejection rate estimates across offer and congruency levels (Table 7) shows a significant effect of negative violation on rejection of offers. Additionally, authors ran the analysis for all the trials (positive and negative violation). The predicted means of along with confidence intervals (Table A6) as well as pairwise comparisons (Table A7) have been attached in the appendix section of the manuscript.

**Table 5.** The table shows post hoc comparisons of the average rejection rate and rejection RTs across different prior offer categories.

| Incongruent | Congruent | t | df | p | Effect Size | Lower Limit | Upper Limit |
|---|---|---|---|---|---|---|---|
| ₹100_reject | ₹100_reject | 2.983 | 29.0 | 0.006 | 0.5446 | 0.1564 | 0.925 |
| ₹200_reject | ₹200_reject | 3.542 | 29.0 | 0.001 | 0.6466 | 0.2477 | 1.036 |
| ₹300_reject | ₹300_reject | 4.289 | 29.0 | <0.001 | 0.7831 | 0.3677 | 1.188 |
| ₹400_reject | ₹400_reject | 5.894 | 29.0 | <0.001 | 1.0761 | 0.6185 | 1.522 |
| ₹100_RT | ₹100_RT | 1.906 | 29.0 | 0.067 | 0.3480 | -0.0236 | 0.714 |
| ₹200_RT | ₹200_RT | 0.206 | 29.0 | 0.839 | 0.0375 | -0.3208 | 0.395 |
| ₹300_RT | ₹300_RT | 2.975 | 29.0 | 0.006 | 0.5432 | 0.1551 | 0.923 |
| ₹400_RT | ₹400_RT | 4.902 | 29.0 | <0.001 | 0.8950 | 0.4645 | 1.314 |

*Note:* The lower and upper limits have been calculated for 95% confidence intervals.

**Fig 4.**
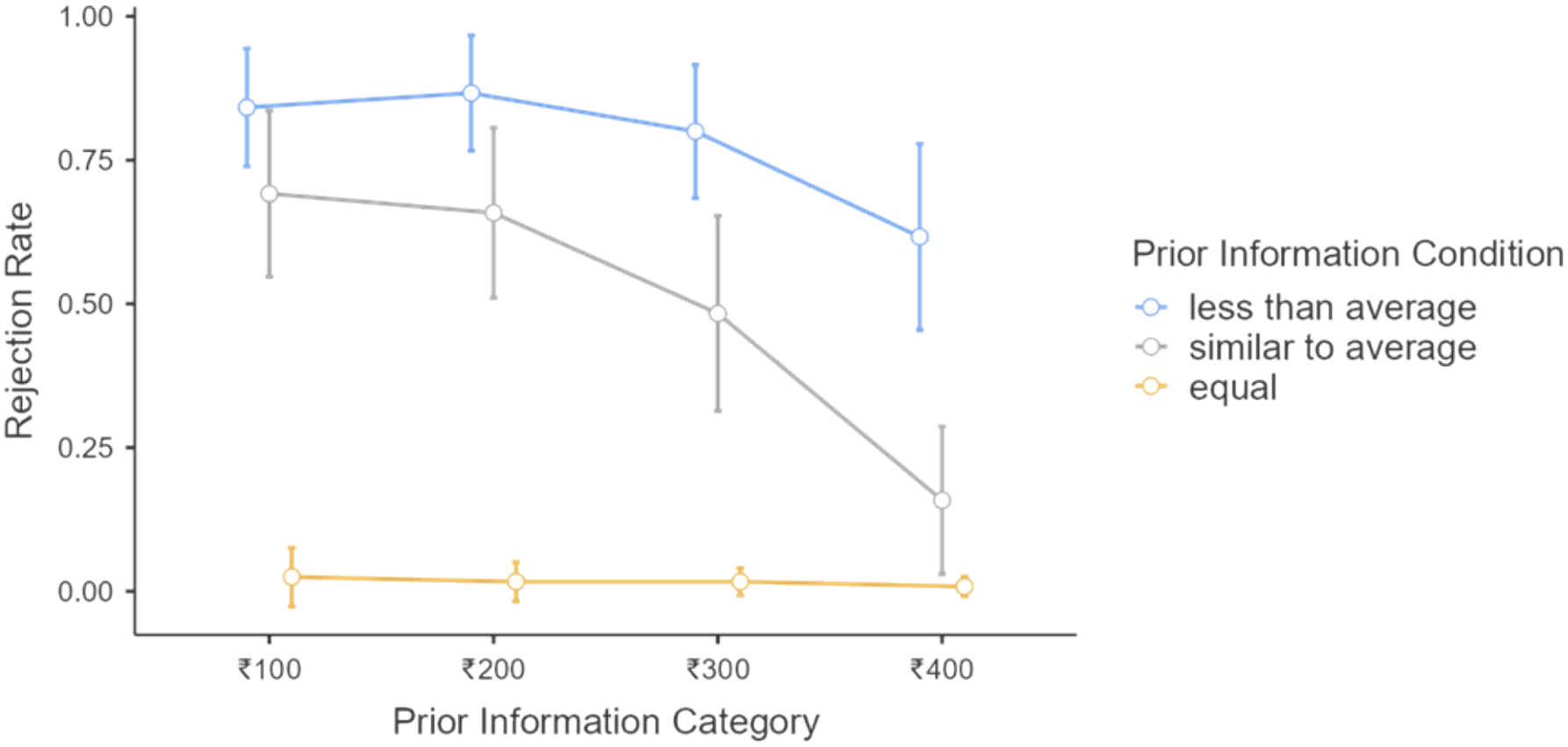
Figure Showing Mean Rejection Rate of Offers Across Different Conditions and Categories of Prior Information *Note:* The figure shows the reduction in rejection rate across distinct prior information categories and prior information conditions

**Table 6.**
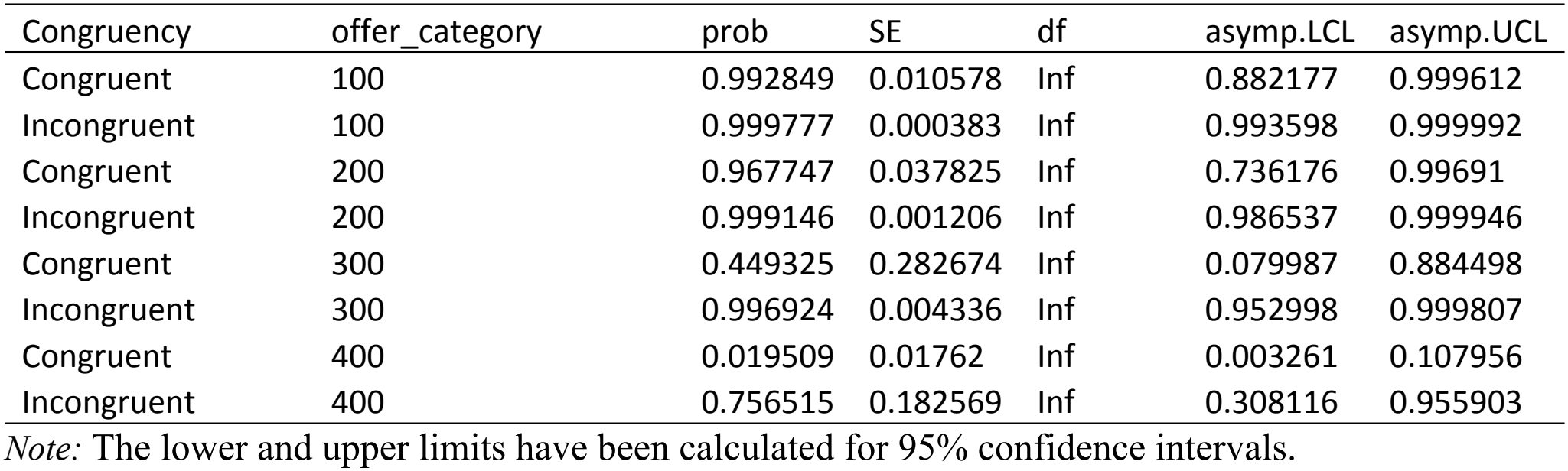
Table showing estimated probability of rejection at each offer level across conditions of congruency.

| Congruency | offer_category | prob | SE | df | asymp.LCL | asymp.UCL |
|---|---|---|---|---|---|---|
| Congruent | 100 | 0.992849 | 0.010578 | Inf | 0.882177 | 0.999612 |
| Incongruent | 100 | 0.999777 | 0.000383 | Inf | 0.993598 | 0.999992 |
| Congruent | 200 | 0.967747 | 0.037825 | Inf | 0.736176 | 0.99691 |
| Incongruent | 200 | 0.999146 | 0.001206 | Inf | 0.986537 | 0.999946 |
| Congruent | 300 | 0.449325 | 0.282674 | Inf | 0.079987 | 0.884498 |
| Incongruent | 300 | 0.996924 | 0.004336 | Inf | 0.952998 | 0.999807 |
| Congruent | 400 | 0.019509 | 0.01762 | Inf | 0.003261 | 0.107956 |
| Incongruent | 400 | 0.756515 | 0.182569 | Inf | 0.308116 | 0.955903 |

*Note:* The lower and upper limits have been calculated for 95% confidence intervals.

**Table 7.** Table showing the estimated rejection rate comparisons across conditions of congruency and offer level.

| contrast | offer_category | odds.ratio | SE | df | null | z.ratio | p.value |
|---|---|---|---|---|---|---|---|
| Congruent / Incongruent | 100 | 0.030973 | 0.030146 | Inf | 1 | -3.56994 | 0.000357 |
| Congruent / Incongruent | 200 | 0.025655 | 0.022996 | Inf | 1 | -4.08646 | 4.38E-05 |
| Congruent / Incongruent | 300 | 0.002517 | 0.0023 | Inf | 1 | -6.55154 | 5.69E-11 |
| Congruent / Incongruent | 400 | 0.006404 | 0.005356 | Inf | 1 | -6.0393 | 1.55E-09 |

*Note:* The comparison includes the rejection rate of offer category ₹100-₹400

### Response Times (RT)

To investigate the effect of social cue (in)congruency on cognitive processing of inequity aversion rejection RTs were analysed. There were significant main effects for both prior information category (*F* (3, 87) = 15.49, *p* < 0.001, Partial *η^2^* = 0.348) and condition (*F* (2,58) = 77.61, *p* < 0.001, Partial *η^2^* = 0.728) on processing times of offers. Importantly, a significant interaction effect (*F* (6, 174) = 8.13, *p* < 0.001, Partial *η^2^* = 0.219) suggests that participants were slower to reject inequality, when offers were incongruent with the prior information (ref Fig. 5). Also, post hoc comparisons revealed that participants took significantly more time to reject offers in ₹100-similar to average condition than ₹100 – equal condition (*t* (29) *=* 8.983*, p < 0.001*); Further, a linear mixed model was conducted on decision choices modelling across all 1,680 trials with random intercept for participant ID was performed. Moreover, a Generalized Linear Mixed-Effects Model (GLMM) predicting response times for trials excluding the equal offers was performed. The model considered Offer Category, Cue Condition, and their interaction as fixed effects whereas participant ID was included as random slopes. However, the estimated means with confidence interval limits (table 8) of overall – log transformed RTs, irrespective of the participants’, decision to accept or reject and pairwise comparisons (table 9) did not show a significant effect of negative violation on time taken to respond to offers. Additionally, analysis for all the trials (positive and negative violation) showing predicted means with confidence intervals (Table A6) and pairwise comparisons (Table A7) has been attached in the appendix section of the manuscript.

**Fig 5.**
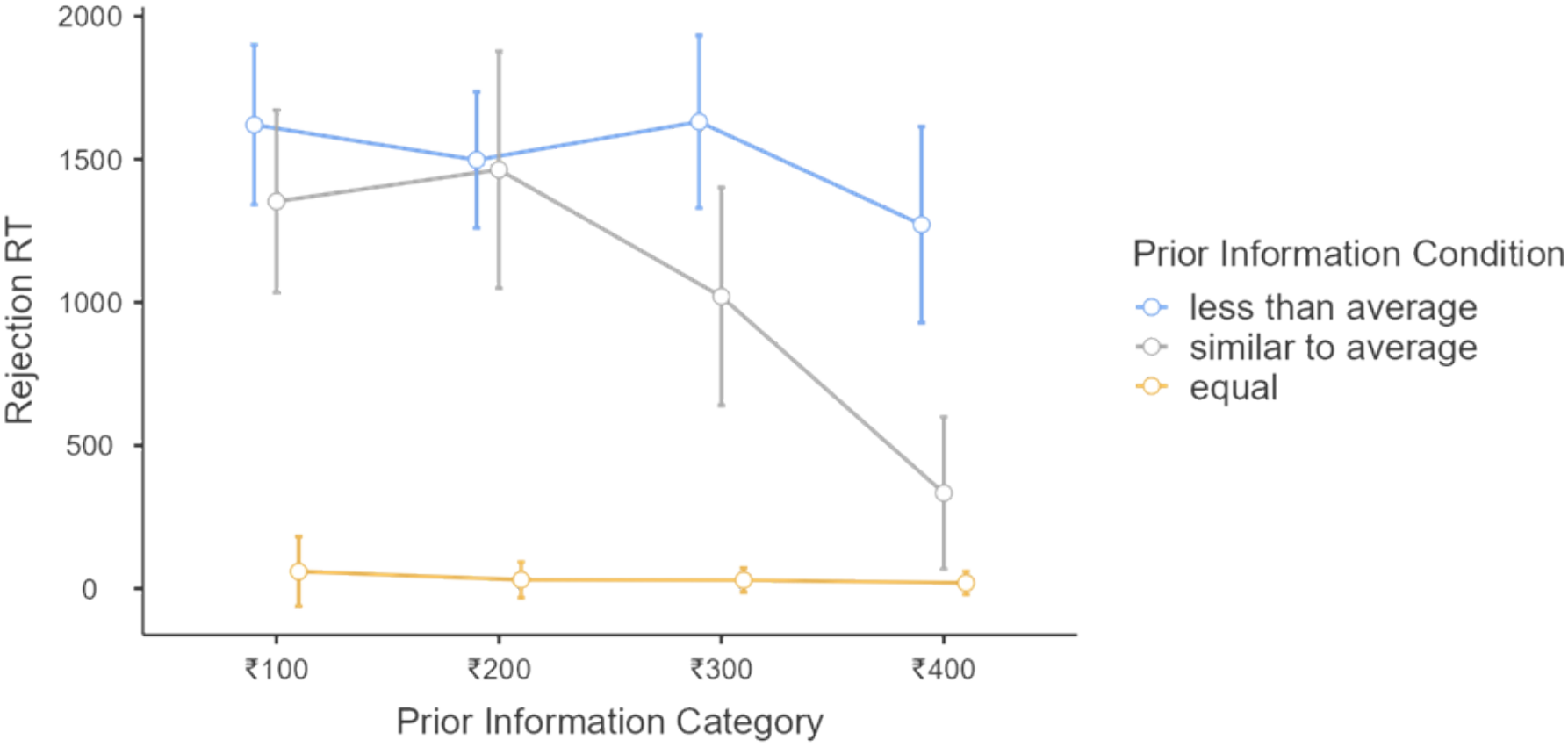
Figure showing mean rejection RT of offers across different conditions and categories of prior information. *Note:* The figure shows the rejection RTs across distinct prior information categories and prior information conditions

**Table 8.** Table Showing Summary of ANOVA of Performance Scores on Prior Information Category (₹100, ₹200, ₹300, ₹400) and Prior Information Condition (less than average, similar to average, equal split)

|  | Sum of Squares | df | Mean Square | F | Sig. | Partial *η<sup>2</sup>* |
|---|---|---|---|---|---|---|
| Rejection Rate (Category) | 3.92 | 3 | 1.30 | 22.0 | <0.001 | 0.0431 |
| Error (Category) | 5.17 | 87 | 0.05 |  |  |  |
| Rejection Rate (Condition) | 35.86 | 2 | 17.92 | 113.9 | <0.001 | 0.797 |
| Error (Condition) | 9.13 | 58 | 0.15 |  |  |  |
| Rejection Rate (Category X Condition) | 2.60 | 6 | 0.43 | 11.2 | <0.001 | 0.278 |
| Error (Category X Condition) | 6.74 | 174 | 0.03 |  |  |  |
| Rejection RT (Category) | 13000000 | 3 | 4330000 | 15.49 | <0.001 | 0.348 |
| Error (Category) | 24300000 | 87 | 279140 |  |  |  |
| Rejection RT (Condition) | 136000000 | 2 | 67900000 | 77.61 | <0.001 | 0.728 |
| Error (Condition) | 50700000 | 58 | 874565 |  |  |  |
| Rejection RT (Category X Condition) | 12900000 | 6 | 2140000 | 8.13 | <0.001 | 0.219 |
| Error (Category X Condition) | 45900000 | 174 | 263682 |  |  |  |

*Note:* The table shows that there is a significant main effect of prior information categories and conditions on rejection rate and rejection RTs. Also, a significant interaction effect of variables was observed on rejection rate and RTs.

**Table 9.** Table showing the estimated means of overall RTs across conditions of congruency and offer category.

| Congruency | offer_category | emmean | SE | df | lower.CL | upper.CL |
|---|---|---|---|---|---|---|
| Congruent | 100 | 7.430363 | 0.062562 | 31.85156 | 7.302905 | 7.557822 |
| Incongruent | 100 | 7.485535 | 0.060709 | 34.50837 | 7.362226 | 7.608845 |
| Congruent | 200 | 7.497388 | 0.077609 | 26.68245 | 7.338058 | 7.656718 |
| Incongruent | 200 | 7.403136 | 0.074548 | 28.13876 | 7.250465 | 7.555806 |
| Congruent | 300 | 7.530648 | 0.072889 | 24.35665 | 7.380329 | 7.680966 |
| Incongruent | 300 | 7.498643 | 0.075594 | 25.60895 | 7.343142 | 7.654145 |
| Congruent | 400 | 7.503969 | 0.082185 | 25.71803 | 7.334945 | 7.672994 |
| Incongruent | 400 | 7.614054 | 0.075226 | 27.93943 | 7.459946 | 7.768162 |

*Note:* The lower and upper limits have been calculated for 95% confidence intervals.

**Table 10.** Table showing statistical contrast on log transformed RTs across different conditions of congruency and offer level.

| Contrast | Offer_category | Estimate | SE | df | t.ratio | p.value |
|---|---|---|---|---|---|---|
| Congruent - Incongruent | 100 | -0.05517 | 0.06901 | 138.059 | -0.79945 | 0.42540 |
| Congruent - Incongruent | 200 | 0.09425 | 0.06901 | 138.059 | 1.36573 | 0.17424 |
| Congruent - Incongruent | 300 | 0.03200 | 0.06901 | 138.059 | 0.46374 | 0.64356 |
| Congruent - Incongruent | 400 | -0.11008 | 0.06901 | 138.059 | -1.59515 | 0.11296 |

*Note:* The RT comparisons did not show a significant difference in response times

## Discussion

The current experiment investigated the effect of (in)congruency between expectations and actual offers on participants’ response to inequality. In the experiment, unequal offers were rejected significantly more than equal offers, with the rejection rate decreasing as the offered amount increased (Liu et al., 2023). Also, participants were faster to respond to equal offers as compared to unequal offers which suggest that for equality preference was revealed by the screened-in participants. In parallel, a motivation for equal resource distribution is observed in the rejection of unequal offers in the ultimatum game (Buskens et al., 2023).

Notably, different categories and (in)congruency of prior information (₹100, ₹200, ₹300, ₹400) affected the disadvantaged inequity aversion. Thus, individuals rejected unequal offers when the prior information was incongruent as compared to when they were congruent with the offer. The increased response times for incongruent trials reflects that participants incurred a processing cost to evaluate incongruent trials. Based on the RT findings it could be inferred that additional processing was required to resolve mismatched expectations while responding to offer inequity. If inequity aversion was absolute then the prior information should not affect the temporal responses. Instead, the processing cost identifies a comparative mechanism where individuals reconcile the offer against the prior information, suggesting that inequity aversion is a computationally relative process. If inequity aversion were absolute, then participants would respond at similar speed to different levels of numerical inequality.

Furthermore, the relative nature of inequity aversion is most evident in the interaction between offer categories. For example, the rejection rate for a specific amount (e.g., ₹200) was significantly higher when it violated a ₹300 expectation than when it matched a ₹200 expectation. This demonstrates that the aversion is not defined in the inequality itself, but in the distance between the expected and received amounts.

Moreover, the inflated response times suggest that during incongruent conditions participants had to evaluate the offer with respect to the threshold set by prior information. Similar to the current observations, it was reported that people compare their shares with others during resource distribution and are extremely sensitive to receiving unequal shares (Tricomi et al., 2010). In the current work “average offer” might have served as a reference point to the responders to perceive offers in UG. Therefore, responders would have compared the offers against the prior information of the “average offer” before UG decisions. In the current experiment, “average offer” provided to responders may have acted as a benchmark for participants to adjust their rejection thresholds. Unequal offers incongruent with the prior information were rejected more than the unequal offers congruent with the prior information. Similarly, prior information influenced the rejection threshold of participants and influenced the acceptance of inequality in resource distribution (Civai & Sanfey, 2021).

Also, the confound of reactive control in a block wise design, where participants simply wait for the offer to appear (Suh & Bugg, 2021) was resolved using a trial wise cue presentation. The significant effect of trial wise congruency on both rejection rates and response times suggests that participants were proactively integrating the prior information to form explicit expectations. Similarly, it is suggested that priming responders with prior information of proposer’s “average offers” significantly affected the rejection rate (Sanfey, 2009). Our findings extend this by showing that these thresholds are not static; rather, they are updated trial-to-trial, as evidenced by the shift in rejection rates when the same offer followed different prior categories. This suggests that participants’ decisions were influenced by the expectation evoked in a trialwise manner as opposed to responding reactively to the offers (Bugg & Smallwood, 2016).

Prior information might also generate expectations about upcoming offers and the received money is evaluated in relation to these expectations. Likewise, it has been found that the expectation evoked by manipulating prior information affects the rejection in UG (Vavra et al., 2018). Through expectations, prior information influences the decision-making process responsible for the evaluation of offers in UG. Aligned with our findings, knowing the interacting partner to be “generous” or “selfish” evoked different expectations of offers which affected the rejection behaviour (Marchetti et al., 2011). Therefore, a trivial positive or a negative description of the proposer plays a crucial role in the rejection behaviour of the responders. Similarly, it has been reported that proposers’ moral description evoke expectations in UG and offers inconsistent to the expected money are rejected by the responders (Chen et al., 2023). Hence, current findings suggest that violations in the expectations play a crucial role in rejection behaviour of participants. For instance, in the present study when people were prior informed of a higher amount, but received less than the informed amount they significantly rejected the offer.

Furthermore, it is critical to distinguish between the directional valences of expectation violations in the present study. For instance, in the present study, incongruency entails two qualitatively distinct psychological phenomena: negative expectation violations (receiving an offer that was ’less than average’) and positive expectation violations (receiving an ’equal’ ₹500 offer when expecting a lower amount). The observations show that inflation in rejection rates and RT are primarily driven by negative expectation violations. Conversely, for positive violations (₹500 offers), the equality preference might override cue-based processing which might be leading to rapid acceptance. These observed findings align with the predictive coding framework of social cognition wherein an event incongruent with prior information, generates a prediction error (Costa et al., 2024). In the context of UG framework, a negative prediction error (cued for a larger offer but receiving a smaller amount) signals a breach of norm compliance or a negative affect (Frascaroli et al., 2024). This prediction error leads to an inflated processing cost, which is reflected in the reaction time inflation (*t*=4.743), which might explain the rejection response.

Another perspective to explain the observed results is offered by the Dual-process models of economic decision-making suggests that responding to (in)equality involves competing automatic vs. controlled processes (Hallsson et al., 2018). The competing processes generate conflict and based on the prior (un)availability of prior information (reactive) proactive mode of control is adopted for conflict resolution (Braver, 2012; Zou et al., 2025). In this manner congruent prior information pre-sets participants’ response criterion before the offer appears. In contrast, during incongruent trials, when the offered amount is less than equal, there is a sudden demand to resolve expectancy conflict which depletes cognitive capacity forcing into automatic processing of conflict. Thereby, making participants more sensitive to social frustration and consequently more likely to enforce normative rejection.

Finally, loss aversion and reference-dependent utility models (Kahneman, 2011; Kőszegi & Rabin, 2006), indicate that prior cues establish a psychological reference point. When an offer falls below this reference point (negative incongruency), the deviation is coded as a psychological loss, evoking stronger affective devaluation than an equivalent objective offer paired with a congruent expectation. Conversely, positive expectation violations on equal offers hit a ceiling effect, as equal offers already satisfy egalitarian preferences. This valence asymmetry might explain why cue-driven context modulation is pronounced for unequal distributions while absent for equal ones.

### Limitations and Future Directions

A key methodological consideration of the present study is that cue congruency was not manipulated independently of the objective numerical characteristics of the monetary offers. Although comparing identical offer categories across differing prior information conditions allowed us to partially isolate expectation violations from objective unfairness, the observed behavioural and RT effects may still reflect a joint contribution of both expectation violations and baseline offer inequity. Notably, response times in economic decision tasks provides evidence that cue–offer incongruency modulates processing time while holding objective offer value constant reflect processing of personal financial gain against inequality and the cognitive cost of resolving expectation violations. Hence, our findings demonstrate that cued social expectations significantly modulate inequity judgments and processing times, they do not entirely rule out underlying objective threshold calculations. Thus, findings should be interpreted with appropriate caution. In conclusion, the current study serves as evidence for expectation-modulated (in)equality processing rather than a definitive disproof of absolute inequity aversion. Future studies should employ fully parametric, decoupled cue-offer designs to further disentangle these overlapping factors. Also, employing computational approaches, such as Drift-Diffusion Modelling (DDM), could further decompose these RT distributions into distinct processing costs.

## Conclusion

In conclusion, the current study serves as evidence for expectation-modulated (in)equality processing rather than a definitive disproof of absolute inequity aversion. The present study provides evidence that prior cues modulate inequality judgments under negative violation direction for offer values ranging from ₹100-₹400, while acknowledging that expectation violation cannot be isolated from magnitude, fairness, cue content, and violation direction. Also, the study neither claims that cue congruency is a primary mechanism underlying resource allocation decisions nor implies overriding of objective inequity aversion. Moreover, the study is not evidence that expectation violation valence independently determines rejection behaviour.

## Declarations

## Acknowledgement

We extend our gratitude to Dr. Jay Prakash for their valuable inputs in manuscript preparation. Also, I thank IIT Bombay for all institutional level support.

## Ethics approval and consent to participate

The study is approved under Institute Ethics Committee belonging to Indian Institute of Technology Bombay. IEC No.:IITB-IEC/2022/020. All procedures performed in this study involving human participants were in accordance with the ethical standards of the Institute Ethics Committee (Reference number: IITB-IEC/2022/020) and with the 1964 Helsinki Declaration and its later amendments. Informed consent was obtained from all individual participants included in the study.

## Consent for publication

Not Applicable

## Availability of data and materials

The datasets used and/or analysed during the current study are not publicly available due to participant privacy considerations but are available from the corresponding author on reasonable request.

## Code availability

Not Applicable

## Authors’ contributions

VK and AK Conceptualization, VK Collected Data, Analysed, and Prepared Figures, VK Drafted Manuscript, VK and AK Edited and Revised Manuscript and AK approved final version of manuscript.

## Open Practices Statement

Data or materials for the experiments are available upon request, and none of the experiments was preregistered.

